# Leaf ionomic data improve genomic prediction for soybean lines and their progeny under contrasting water conditions

**DOI:** 10.64898/2026.11.29.770086

**Authors:** Hinano Tarumoto, Yoshihiro Ohmori, Yusuke Toda, Mai Tsuda, Akito Kaga, Hisashi Tsujimoto, Hiroyoshi Iwata, Kengo Sakurai

## Abstract

The ionome, which refers to the elemental composition of an organism, reflects the genetic background as well as environmental conditions and can serve as an indicator of plant physiological status. However, whether ionomic information can be used to improve genomic prediction remains unclear. In this study, we evaluated the usefulness of leaf ionomic data for predicting phenotypic and genotypic values in soybean (*Glycine max* (L.) Merr.). Field trials under irrigation and drought treatment conditions were conducted using 186 recombinant inbred lines (RILs) in 2019 and 2020 as well as 947 progeny derived from crosses among selected RILs in 2021. Eight aboveground traits were measured in both populations. Additionally, 19 ionomic values were measured using the leaves of RILs. Within each environment, phenotypic values predicted using genomic and ionomic data were more accurate than those predicted on the basis of genomic data alone for at least seven of the eight traits in all four year and treatment combinations. For predictions across years and treatments, the benefit of ionomic information depended on the trait and the target environment; for fresh shoot weight, prediction accuracy improved by 33% on average when drought was the target environmental condition. A genomic prediction model incorporating ionomic information from the training RIL population increased the accuracy of predicted genotypic values in the progeny population, for which only genomic data were available. This model outperformed models using genomic data alone or incorporating spatial distance kernels for several traits, including fresh shoot weight and number of nodes under drought treatment conditions. These results demonstrate the usefulness of leaf ionomic data for predicting phenotypes. Furthermore, they suggest that ionomic data collected only from the training population can improve the prediction of genotypic values in progeny derived from crosses.

## 1 INTRODUCTION

Genomic prediction uses genome-wide marker data to predict genomic estimated breeding values (Meuwissen et al., 2001). It enables the evaluation of individuals whose phenotypes have not been determined, thereby facilitating the early identification of candidates for selection. Genomic prediction has been widely adopted in animal breeding, particularly for breeding dairy cattle, and is increasingly being used in plant breeding (Hayes et al., 2009; Jannink et al., 2010). Prediction accuracy is often evaluated by cross-validation within the same year and population. In practical breeding programs, the main objective is to predict genomic estimated breeding values of progeny from the current population or of individuals whose genetic backgrounds differ from those in the training population (Bernal-Vasquez et al., 2017; Runcie, 2026). Predictions for progeny derived from the training population may be less accurate than predictions based on cross-validation within the population (Hofheinz et al., 2012), indicating that cross-validation does not necessarily reflect prediction accuracy in practical breeding programs.

The usefulness of information beyond genomic data has been explored to improve prediction accuracy. Prediction models that incorporate genotype by environment interactions through environmental covariates, such as weather and soil conditions, can account for differences in genetic responses across environments (Jarquín et al., 2014). Environmental covariates are often defined for each environment as a whole and cannot capture variations among individuals within the same environment. Kernels based on physical distances between plots can account for spatial heterogeneity within a field (Elias et al., 2018; Ishimori et al., 2021). Although kernels based on physical distances may account for spatial variation, they cannot directly capture differences in the physiological status of individual plants. Aerial images have mainly been used to characterize canopies at the plot level (Bai et al., 2022; Krause et al., 2019; Sun et al., 2019). Canopy temperature and vegetation indices obtained from aerial imagery have been used as secondary traits to improve the genomic prediction of yield across breeding cycles (Sun et al., 2019). Kernels derived from hyperspectral data can improve prediction accuracy (Krause et al., 2019). Incorporating information regarding the physiological status of individual plants may be conducive to increasing prediction accuracy.

The ionome, which refers to the composition of mineral nutrients and trace elements in an organism (Salt et al., 2008), reflects the physiological status of plants (Baxter et al., 2008; Baxter, 2009, 2015). In *Arabidopsis thaliana*, comprehensive ionome profiling is useful for identifying genes involved in elemental homeostasis (Lahner et al., 2003). The ionome is influenced by genetic factors as well as by the developmental stage and biotic and abiotic factors (Huang and Salt, 2016; Salt et al., 2008). The leaf ionome can be measured by sampling part of a leaf from individual plants and can capture differences among individuals that measurements at the plot level cannot. Integrating ionomic data from individual plants with genomic data may allow prediction models to capture physiological responses that genomic data alone cannot.

Ionomic data have been used to predict various plant states. For example, ionomic profiles have been analyzed to predict nutrient deficiencies in Arabidopsis (Baxter et al., 2008; Campos et al., 2017), oilseed rape, and wheat (D’oria et al., 2021). Machine learning has been applied to predict irrigation conditions on the basis of cotton seed ionomes (Pauli et al., 2018) and developmental stages according to temporal changes in rice leaf ionomes (Miyamoto-Maeta et al., 2021). Ionomic data have also been used to classify plants as high or low yielding in potato (Coulibali et al., 2020), orange (Yamane et al., 2022), and mango (Parent et al., 2013). In a previous study on maize grown hydroponically under Fe-deficient conditions, predictions of physiological and morphological traits based solely on ionomic data were more accurate than those based solely on genomic data for most traits (Stich et al., 2020).

The use of ionomic data from the training population in genomic prediction models can be divided into two scenarios depending on the purpose: predicting phenotypic values or genotypic values. The first scenario involves predicting phenotypic values of individuals when ionomic data are also available. In this case, ionomic data can be directly incorporated into the prediction model as information on the status of each individual, similar to secondary traits such as canopy temperature and vegetation indices (Sun et al., 2019). It remains unclear whether combining ionomic and genomic data improves phenotypic prediction under field conditions. Genotype by water treatment interactions have been observed for leaf ionomic values in soybean (Bellaloui et al., 2013), suggesting that the usefulness of the ionome for predictions may depend on water conditions and target traits. The second scenario involves predicting genotypic values of progeny from the current population. Ionomic data for progeny and the training population cannot be collected in the same environment when promising individuals are selected using DNA extracted from seeds before sowing or when generations are quickly advanced in greenhouses. In this scenario, ionomic information collected only from the training population can be used to correct for nongenetic effects in training phenotypes, thereby increasing the accuracy of estimated genotypic values. Whether this approach improves prediction accuracy for the progeny remains unclear.

The objective of this study was to evaluate the usefulness of leaf ionomic information for predicting phenotypic and genotypic values in soybean. Recombinant inbred lines (RILs) derived from a cross between a major cultivar (Enrei) and a drought-tolerant cultivar (PK 73-54) as well as a progeny population developed by crossing selected RILs followed by one generation of selfing were grown in a field under irrigation and drought treatment conditions. For the first scenario, we predicted the phenotypic values of RILs (1) within each year and water treatment combination and (2) across years and water treatments to evaluate how the usefulness of ionomic information depends on the water treatment and trait. For the second scenario, we (3) predicted the genotypic values of progeny derived from crosses among the RILs and grown in a different year, separately for each water treatment using ionomic information available only for RILs to account for nongenetic effects; we compared this approach with an existing method based on physical distances between individuals. This analysis was conducted to evaluate whether ionomic information collected only from the training population can improve the accuracy of predicted genotypic values for the progeny.

## 2 MATERIALS AND METHODS

### 2.1 Experimental setup

In this study, field trials were conducted using 186 ‘E71N’ RILs derived from a cross between Enrei (JP 28862; National Agriculture and Food Research Organization (NARO) Genebank), a major soybean cultivar in Japan, and PK 73-54 (JP 241833), an Indian drought-tolerant cultivar, as well as a progeny population comprising 947 genotypes. The progeny population was developed from 14 crosses among eight selected RILs, followed by one generation of selfing. Table S1 summarizes the 14 cross combinations and the number of genotypes obtained from each combination.

Field trials were conducted using RILs in 2019 and 2020 as well as with the progeny population in 2021 in an experimental field at the Arid Land Research Center, Tottori University, Japan (35°32′ N, 134°12′ E; 14 m above sea level), where destructive measurements and yield measurements were performed. The dates of sowing, thinning, destructive measurements, and yield measurements in each year are summarized in Table 1.

**Table 1.** Dates of field operations in each year.

| Year | Population | Sowing | Thinning | Destructive measurement | Yield measurement |
|---|---|---|---|---|---|
| 2019 | RILs | July 10 | July 24 | September 9 to 11 | December 3 to 5 |
| 2020 | RILs | July 8 | July 24 | September 7 to 9 | November 17 to 18 |
| 2021 | progeny | July 7 | July 21 | September 6 to 8 | December 6 to 8 |

The experimental field contained sandy soil with high water permeability. Each year, white mulching sheets (Tyvek, DuPont, DE, USA) were laid over the ridges in both treatments to prevent rainwater from infiltrating the soil and to regulate soil water conditions. For the drought treatment, the field was not irrigated after sowing to induce drought stress. For the irrigation treatment, watering tubes (JKC Agro, Kumamoto, Japan) were installed under the mulching sheets. The field was irrigated daily at a flow rate of 1.1 L h^−1^ m^−1^ during three time periods: 7:00–9:00, 12:00–14:00, and 16:00–17:00, starting at thinning. Before sowing, fertilizer was applied to the field at rates of 13, 6.0, 20, 11, and 7.0 g m^−2^ of N, P, K, Mg, and Ca, respectively.

The field layout was the same as that described by Sakurai et al. (2022). Each treatment consisted of two ridges, each 30 cm high and 136 cm wide, with a gap of 294 cm between the edges of the two ridges. Two rows were arranged on each ridge and separated by 50 cm. Each row was divided into microplots separated by 80 cm, with each microplot containing four planting holes spaced 20 cm apart. Two or three seeds were sown in each planting hole, with the resulting seedlings thinned to one plant per hole. For each treatment, one microplot was randomly assigned to each RIL in 2019 and 2020, whereas 8 or 16 microplots were randomly assigned to each cross combination in 2021 (Table S1). In 2021, each individual in the progeny population had a distinct genotype, even within the same microplot.

### 2.2 Genotype data

For each plant, genomic DNA was extracted from young fresh leaves (0.3 g) using guanidine hydrochloride (Sigma-Aldrich, MO, USA) and proteinase K (Qiagen, CA, USA) as previously described Tsuda et al. (2015) with minor modifications. Targeted amplicon sequencing was conducted for the 186 RILs and their parents using an Ion AmpliSeq Library Kit 2.0 and Ion S5 system (Thermo Fisher Scientific, MA, USA), as described by the manufacturer. The obtained read data for 1,048 target regions, which were widely interspersed throughout the genome, were mapped to calculate the variant frequency of the reads aligned to the assembly version Wm82.a4.v1 in CLC Genomics Workbench v12 (Qiagen) using established parameters Yamatani et al. (2021). Among 2,449 variants, 54 single nucleotide polymorphisms (SNPs) with a missing rate greater than 30% and 401 indels were removed. When multiple SNPs were detected within the same target region, only a single SNP was retained. After filtering, 579 SNPs were retained for the 186 RILs. These SNPs were genotyped for 947 progeny. SNP genotypes were coded as -1, 0, and 1 according to variant frequency, representing homozygosity for the Enrei allele, heterozygosity, and homozygosity for the PK 73-54 allele, respectively.

### 2.3 Phenotype data

For destructive measurements, the second and third plants in each microplot were harvested to collect phenotypic data. The following five growth-related traits were recorded: main stem length, fresh shoot weight, growth stage, number of branches, and number of nodes. Growth stages were assessed using the criteria in Table 2, which were modified from Fehr and Caviness (1977). Growth stages were scored in increments of 0.5 to accommodate plants that could not be clearly assigned to a single stage. Main stem length was measured to the nearest 1 cm from the cutting point at ground level to the growing point. For leaf ionomic analyses, the youngest fully expanded leaf without visible insect damage or disease symptoms was collected from the main stem of each plant. The collected leaves were dried and analyzed intact without grinding using an X-ray fluorescence spectrometer (MESA-50, HORIBA, Kyoto, Japan). Ionomic values for 19 elements (As, Br, Ca, Cd, Cl, Co, Cs, Cu, Fe, K, Mn, Mo, Ni, P, Rb, S, Si, Sr, and Zn) were obtained based on their X-ray fluorescence intensities.

**Table 2.** Growth stage categories.

| Category | Description | Corresponding R-stage |
|---|---|---|
| 1 | Before flowering |  |
| 2 | Just after flowering | R1 |
| 3 | Terminal flowering | R2–R3 |
| 4 | Small pods (1 cm) up to the 4th node | R4 |
| 5 | Pod width near maximum, seed 5 mm | R5 |
| 6 | Maximum seed enlargement | R6 |
| 7 | At least one yellowing pod on the main stem | R7 |
| 8 | Most pods dried | R8 |

For yield measurements, the first and fourth plants in each microplot were harvested to collect phenotypic data. Three yield-related traits were measured: number of seeds, ten-seed weight, and total seed weight. For destructive measurements of RILs in 2019 and 2020, growth-related traits and leaf ionomic data were collected, whereas only growth-related traits were collected for the progeny population in 2021. Yield-related traits were measured in all three years. For RILs, phenotypic data were averaged across plants within each microplot before analyses.

For the phenotypic data of RILs in 2019 and 2020, best linear unbiased estimates (BLUEs) of each genotype were calculated for each treatment using the following model:

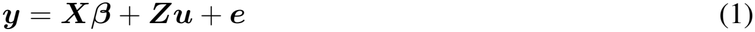

where ***y*** is an *N ×* 1 vector of phenotypic values of one of the eight aboveground traits or leaf ionomic values of one of the 19 elements, ***β*** is a 2 *×* 1 vector of fixed effects consisting of the intercept and the year effect of 2020 relative to 2019, ***u*** is an *n ×* 1 vector of fixed genotype effects, ***X*** and ***Z*** are design matrices for ***β*** and ***u***, respectively, ***e*** is an *N ×* 1 vector of residuals assumed to follow 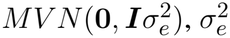 is the residual variance, *N* is the number of observations, and *n* is the number of RILs. The model was fitted for each trait and each element, and the resulting estimates of ***u*** were used as the BLUEs of each genotype.

### 2.4 Kernels

#### 2.4.1 Genomic kernels

The genomic relationship matrix (***G***) was calculated on the basis of the first method of VanRaden (2008). Considering that all RILs were derived from a cross between two inbred parents, allele frequencies in the base population were set to 0.5. Under this assumption, ***G*** is proportional to the following form, which is one-half of the original genomic relationship matrix and was used in this study:

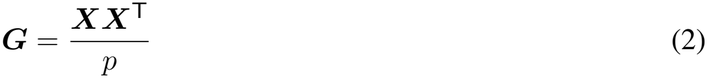

where ***X*** is an *n ×p* SNP score matrix coded as *−*1 and 1 for homozygous genotypes and 0 for heterozygous genotypes, *n* is the number of genotypes, and *p* is the number of SNPs. The genomic relationship matrix was calculated from the SNP score matrix of all individuals in RILs and progeny populations (***X***_all_; *n* = 1133, *p* = 579) and is denoted as ***G***_all_. Submatrices of ***G***_all_ corresponding to RILs and to the progeny population are denoted as ***G***_RIL_ and ***G***_progeny_, respectively. ***G***_RIL_ was used in models trained and evaluated within the RIL population, and ***G***_progeny_ was used to estimate the genotypic values of the progeny population (Equation 10).

#### 2.4.2 Ionomic kernels

We constructed a linear kernel (***K***_linear_) and a Gaussian kernel (***K***_gaussian_) to represent the similarity between individuals on the basis of leaf ionomic data. The linear kernel matrix (***K***_linear_) and the elements *k*(***z***_*i*_, ***z***_*j*_) of the Gaussian kernel (***K***_gaussian_) were calculated as follows:

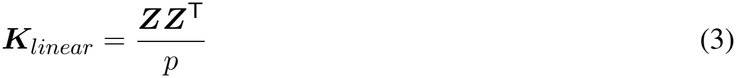

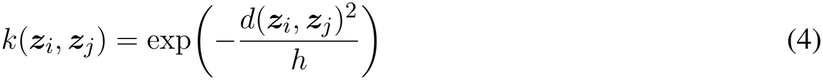

where ***Z*** is an *n* × *p* matrix of ionomic values standardized for each element, *n* is the number of samples and *p* is the total number of elements (*p* = 19). The vector ***z***_*i*_ = (*z*_*i*1_, …, *z*_*ip*_)^*T*^ corresponds to the sample in the *i*th row of ***Z***, and *d*(***z***_*i*_, ***z***_*j*_)^2^ is calculated as follows:

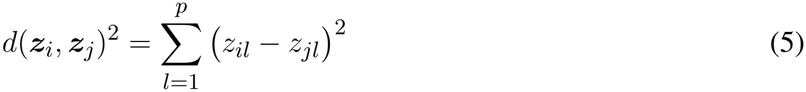

where *d*(***z***_*i*_, ***z***_*j*_)^2^ is the squared Euclidean distance between the ionomic profiles of the *i*th and *j*th samples, and *h* is a parameter. We set *h* to half the median of the squared Euclidean distances between all sample pairs.

For models using only RIL data, two types of ionomic kernels were constructed. The first type comprised kernels calculated separately for each year and treatment combination: 2019 irrigation, 2019 drought, 2020 irrigation, and 2020 drought. The corresponding sample sizes were *n* = 187, 186, 190, and 186, respectively. These kernels are denoted as ***K***_linear,each_ and ***K***_gaussian,each_. The second type comprised kernels calculated using samples from all treatment groups in both 2019 and 2020 (*n* = 749). These kernels are denoted as ***K***_linear,RIL_ and ***K***_gaussian,RIL_.

The ionome is considered to reflect the physiological status of individual plants, and ionomic values are determined by both genetic and environmental effects. For the prediction model applied to the progeny population, an ionomic residual similarity kernel (***K***_linear,RIL,*ê*_) was constructed for each treatment from the ionomic data of RILs collected in 2019 and 2020 after removing genetic effects. This kernel was used to correct for nongenetic effects in the phenotypes of the training population to improve the estimation of genetic effects for the target traits.

The ionomic residual similarity kernel ***K***_linear,RIL,*ê*_ was calculated from the residuals of the following model fitted to the ionomic data of RILs:

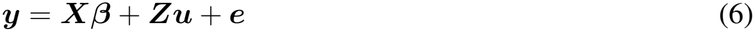

where ***y*** is an *N ×* 1 vector of the leaf ionomic values of one of the 19 elements, ***β*** is a 2 *×* 1 vector of fixed effects consisting of the intercept and the year effect of 2020 relative to 2019, ***u*** is an *n ×* 1 vector of random genotype effects, ***X*** and ***Z*** are design matrices for ***β*** and ***u***, respectively, and ***e*** is an *N ×* 1 vector of residuals. ***u*** and ***e*** are assumed to follow 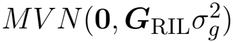 and 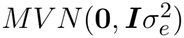, respectively, where 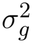 is the genetic variance, 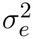 is the residual variance, *N* is the number of observations, and *n* is the number of RILs. The residuals ***ê*** obtained from Equation 6 for each of the 19 elements were standardized to have a mean of zero and a variance of one, and combined into an *N ×*19 matrix (***E***_*ê*_). The kernel was then calculated as follows:

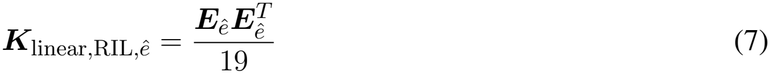

#### 2.4.3 Spatial distance kernels

***K***_linear,RIL,ê_ was constructed to more accurately estimate the genetic effect on the target trait by correcting for nongenetic effects using a kernel derived from the ionome. Another approach to correcting for nongenetic effects involves incorporating the physical distance between individuals as a kernel into the prediction model (Elias et al., 2018; Ishimori et al., 2021). Therefore, we constructed Gaussian kernels 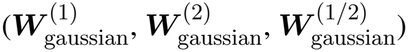 and an exponential kernel (***W***_exponential_) on the basis of the locations of microplots within the field. Gaussian kernel elements were calculated as follows:

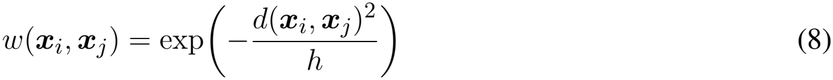

where *d*(***x***_*i*_, ***x***_*j*_)^2^ is the squared Euclidean distance between the field positions of the *i*th and *j*th samples, calculated using the same formula as in Equation 5. The physical distance was determined from the actual field layout described in Section 2.1, namely the ridge width (136 cm), the gap between the edges of the two ridges (294 cm), the distance between the two rows on each ridge (50 cm), and the distance between adjacent microplots within a row (80 cm). *h* is a parameter, and the kernels were constructed for each year and treatment combination. Three values of *h* were considered: median of the squared Euclidean distances between all sample pairs, twice this median, and half this median; the resulting kernels were denoted as 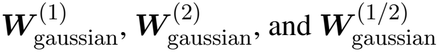, respectively.

The elements of the exponential kernel were calculated as follows:

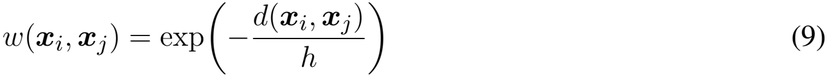

where *d*(***x***_*i*_, ***x***_*j*_) is the Euclidean distance between the *i*th and *j*th samples, and *h* is a parameter. We set the median of the Euclidean distances between all sample pairs as *h*. The resulting kernel was denoted as ***W***_exponential_.

### 2.5 Single- and multi-kernel models for predictions within each year and treatment combination

We constructed five kernel regression models to predict phenotypic values for eight aboveground traits in RILs, with predictions performed for each year and treatment combination. An overview of the five models is provided in Table 3.

**Table 3.** Models for prediction within each year and treatment combination.

| Model name | Kernel | Equation |
|---|---|---|
| Model 1-1 | ***G***<sub>RIL</sub> | ***y*** = ***Z***<sub>*G*</sub>***u***<sub>*G*</sub> + ***e*** |
| Model 1-2 | ***K***<sub>linear,each</sub> | ***y*** = ***Z***<sub>*K*</sub>***u***<sub>*K*</sub> + ***e*** |
| Model 1-3 | ***K***<sub>gaussian,each</sub> | ***y*** = ***Z***<sub>*K*</sub>***u***<sub>*K*</sub> + ***e*** |
| Model 1-4 | ***G***<sub>RIL</sub>, ***K***<sub>linear,each</sub> | ***y*** = ***Z***<sub>*G*</sub>***u***<sub>*G*</sub> + ***Z***<sub>*K*</sub>***u***<sub>*K*</sub> + ***e*** |
| Model 1-5 | ***G***<sub>RIL</sub>, ***K***<sub>gaussian,each</sub> | ***y*** = ***Z***<sub>*G*</sub>***u***<sub>*G*</sub> + ***Z***<sub>*K*</sub>***u***<sub>*K*</sub> + ***e*** |

The five models were designed to address the following objectives. The single-kernel model (Model 1-1) using a genomic kernel (***G***_RIL_) is a standard genomic prediction model; by comparing it with models using ionomic kernels (***K***_linear,each_, ***K***_gaussian,each_), it served as a benchmark for evaluating the usefulness of ionomic data in predictions. Single-kernel models using ionomic kernels (Model 1-2 and Model 1-3) were constructed to evaluate the usefulness of ionomic data in predictions. These models do not require genome-wide marker data for predictions, which can be made using leaf ionomic data alone. Multi-kernel models (Model 1-4 and Model 1-5), which incorporate both genomic kernels and ionomic kernels, were constructed to investigate whether combining ionomic data with genome-wide marker data improves prediction accuracy.

### 2.6 Single- and multi-kernel models trained on three environments to predict each of the four environments

To evaluate the extent to which ionomic data capture the effects of environmental differences between years and water treatments on aboveground phenotypes, we constructed three kernel regression models to predict the phenotypic values of eight aboveground traits in RILs. Each model was trained using data from three environments and used to predict phenotypic values in the remaining environment. An overview of the three models is provided in Table 4.

**Table 4.** Models trained on three environments to predict each of the four environments.

| Model name | Kernel | Equation |
|---|---|---|
| Model 2-1 | ***G***<sub>RIL</sub> | ***y*** = ***Xβ*** + ***Z***<sub>*G*</sub>***u***<sub>*G*</sub> + ***e*** |
| Model 2-2 | ***G***<sub>RIL</sub>, ***K***<sub>linear,RIL</sub> | ***y*** = ***Z***<sub>*G*</sub>***u***<sub>*G*</sub> + ***Z***<sub>*K*</sub>***u***<sub>*K*</sub> + ***e*** |
| Model 2-3 | ***G***<sub>RIL</sub>, ***K***<sub>linear,RIL</sub> | ***y*** = ***Xβ*** + ***Z***<sub>*G*</sub>***u***<sub>*G*</sub> + ***Z***<sub>*K*</sub>***u***<sub>*K*</sub> + ***e*** |

The three models were designed to address the following objectives. Model 2-1, which includes environmental fixed effects (***Xβ***) and the genomic kernel (***G***_RIL_), is a standard genomic prediction model that accounts for differences between environments; by comparing it with models using the ionomic kernel (***K***_linear,RIL_), it served as a benchmark for evaluating the usefulness of ionomic data. Environmental fixed effects were estimated for each year and treatment combination. Model 2-2, which includes both genomic and ionomic kernels without environmental fixed effects, was constructed to evaluate whether ionomic data can capture environmental differences between years and water treatments. Model 2-3, which includes environmental fixed effects in addition to genomic and ionomic kernels, was constructed to evaluate whether ionomic data can capture genotype by environment interactions and phenotypic variation within environments.

### 2.7 Single- and multi-kernel models trained on RILs to predict the progeny population

We constructed six kernel regression models to predict genotypic values for eight aboveground phenotypic traits in the progeny population for each treatment using data from RILs. An overview of the six models is provided in Table 5.

**Table 5.** Models trained using RIL data to predict genotypic values in the progeny population.

| Model name | Kernel | Equation |
|---|---|---|
| Model 3-1 | ***G***<sub>all</sub> | ***y*** = ***Xβ*** + ***Z***<sub>*G*</sub>***u***<sub>*G*</sub> + ***e*** |
| Model 3-2 | ***G***<sub>all</sub>, ***K***<sub>linear,RIL,ê</sub> | ***y*** = ***Xβ*** + ***Z***<sub>*G*</sub>***u***<sub>*G*</sub> + ***Z***<sub>*K*</sub>***u***<sub>*K*</sub> + ***e*** |
| Model 3-3 | ***G***<sub>all</sub>, ***W***<sub>gaussian</sub><sup>(1)</sup> | ***y*** = ***Xβ*** + ***Z***<sub>*G*</sub>***u***<sub>*G*</sub> + ***Z***<sub>*W*</sub>***u***<sub>*W*</sub> + ***e*** |
| Model 3-4 | ***G***<sub>all</sub>, ***W***<sub>gaussian</sub><sup>(2)</sup> | ***y*** = ***Xβ*** + ***Z***<sub>*G*</sub>***u***<sub>*G*</sub> + ***Z***<sub>*W*</sub>***u***<sub>*W*</sub> + ***e*** |
| Model 3-5 | ***G***<sub>all</sub>, ***W***<sub>gaussian</sub><sup>(1/2)</sup> | ***y*** = ***Xβ*** + ***Z***<sub>*G*</sub>***u***<sub>*G*</sub> + ***Z***<sub>*W*</sub>***u***<sub>*W*</sub> + ***e*** |
| Model 3-6 | ***G***<sub>all</sub>, ***W***<sub>exponential</sub> | ***y*** = ***Xβ*** + ***Z***<sub>*G*</sub>***u***<sub>*G*</sub> + ***Z***<sub>*W*</sub>***u***<sub>*W*</sub> + ***e*** |

The six models were designed to address the following objectives. Model 3-1, which includes the year as a fixed effect and the genomic kernel (***G***_all_), is a standard genomic prediction model that accounts for differences between years; it served as a benchmark for models that included the ionomic residual similarity kernel (***K***_linear,RIL,*ê*_) or spatial distance kernels 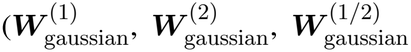, and ***W***_exponential_). Model 3-2, which includes the ionomic residual similarity kernel in addition to the components of Model 3-1, was constructed to evaluate whether ionomic data obtained only from the training population can improve the prediction of genotypic values for progeny. Models 3-3 to 3-6, which include one of the spatial distance kernels instead of the ionomic residual similarity kernel, were constructed to compare the correction for nongenetic effects based on ionomic data with that based on physical distances between individuals.

### 2.8 Evaluation of prediction accuracy

All models were fitted with the `BGLR` package v1.1.4 (Pérez and de Los Campos, 2014) in R v4.3.3. The Gibbs sampler was run for 20,000 iterations, of which the first 1,000 were discarded as burn-in. Models predicting phenotypic values within each year and water treatment combination (Models 1-1 to 1-5) and those predicting each environment from the other three (Models 2-1 to 2-3) were evaluated using 10-fold cross-validation repeated 10 times. Prediction accuracy was calculated as Pearson’s correlation coefficient between observed and predicted values, averaged over the 10 replicates. For Models 2-1 to 2-3, samples with the same genotype were assigned to the same fold to prevent genotype overlap between training and test sets. Environment-specific fixed effects in Models 2-1 and 2-3 do not affect prediction accuracy because they are constant across genotypes within each target environment; prediction accuracy was evaluated using Pearson’s correlation coefficient.

For models trained on RILs to predict genotypic values in the progeny population (Models 3-1 to 3-6), prediction accuracy was evaluated using Pearson’s correlation coefficient between the genotypic values predicted by each model and estimated genotypic values of individual progeny (***û***_progeny_). Estimated genotypic values were obtained for each of the eight aboveground traits and each water treatment using the following model:

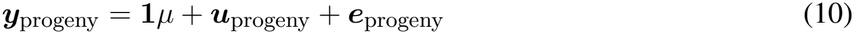

where ***y***_progeny_ is an *n×* 1 vector of the phenotypic values of the progeny population, **1** is an *n ×*1 vector of ones, *µ* is the intercept, ***u***_progeny_ is an *n×* 1 vector of random genotype effects, and ***e***_progeny_ is an *n ×*1 vector of residuals. ***u***_progeny_ and ***e***_progeny_ are assumed to follow 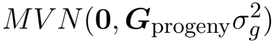 and 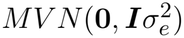, respectively. The value of *n* varies with the treatment and trait (Table S2). Genotypic values were estimated using only phenotypic and genomic relationship data from the progeny population, independently of the RIL training population.

## 3 RESULTS

### 3.1 Principal component analysis and correlations between principal component scores and aboveground phenotypes

Principal component analysis (PCA) was performed using 38 BLUEs for each RIL, consisting of BLUEs of the 19 elements under each of the two water treatment conditions calculated using Equation 1. The first and second principal components explained 17% and 10% of the total variance, respectively (Figure 1a). K, P, S, and Ca had high absolute principal component loadings on the first principal component (Figure 1b). For the first principal component, the signs of the loadings were consistent between the two treatments for all elements except Cd. For the second principal component, the loadings of the same elements differed substantially between the two treatments. For K, P, S, Cu, Ni, Co, Fe, Zn, Cl, Cd, and Cs, the loadings for the second principal component under irrigation treatment conditions were negative, ranging from *−*0.38 to *−*0.18, whereas their absolute values under the drought treatment conditions were all less than 0.1.

**Figure 1.**
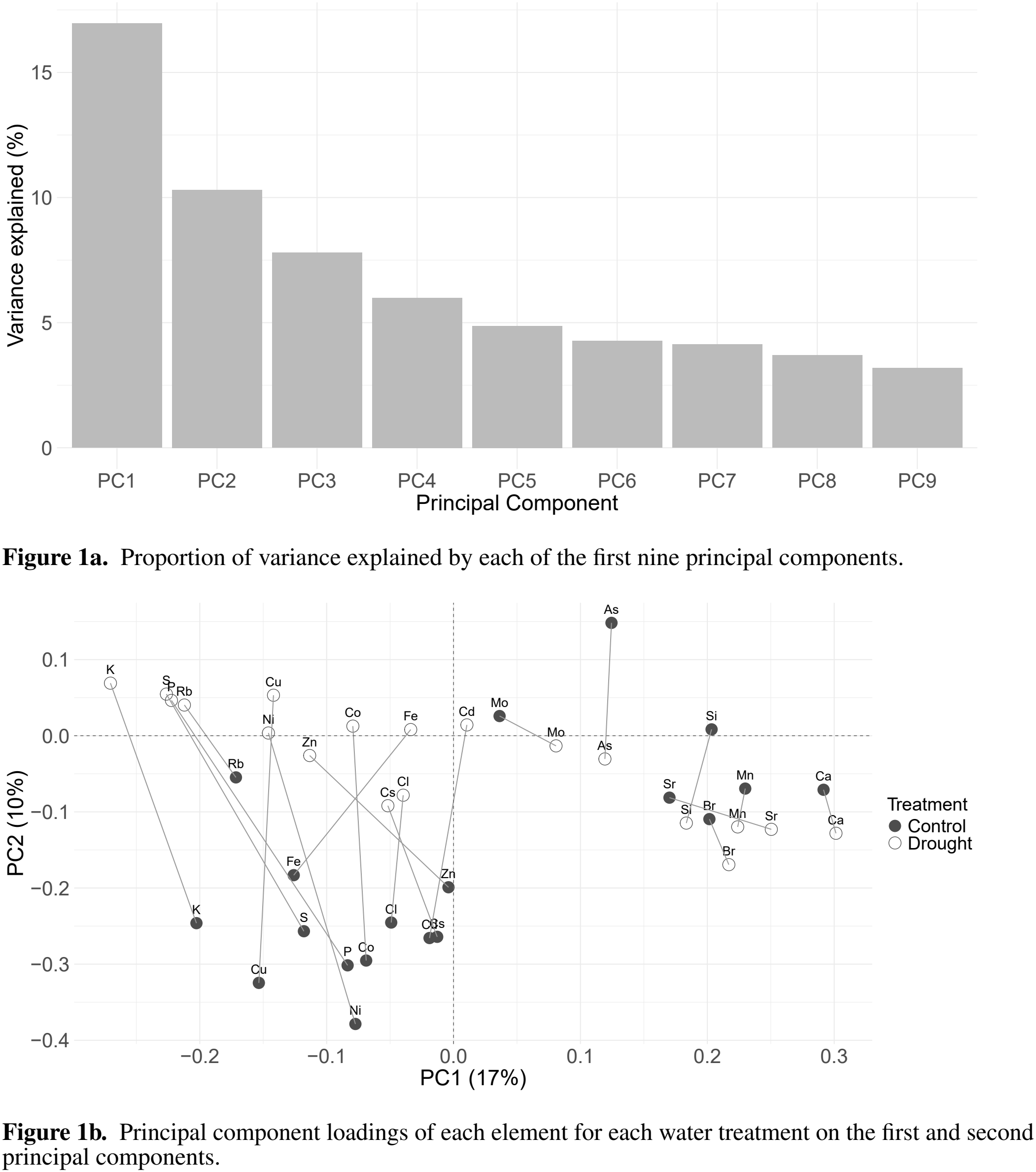
PCA of leaf ionomic data. PCA was performed using BLUEs of the 19 ionomic values under irrigation and drought treatment conditions for each RIL.

For each treatment, Pearson’s correlation coefficients were calculated between the scores for the first and second principal components and BLUEs for the eight aboveground phenotypic traits calculated using Equation 1. The significance of each correlation was tested against the null hypothesis of zero correlation; the resulting *p* values were adjusted for multiple testing using the Holm method across all 32 combinations of principal components, water treatments, and aboveground traits.

For the first principal component, all five growth-related traits measured during destructive measurements had significant correlations in the same direction under both treatment conditions (Figure 2). Of these five traits, only growth stage was positively correlated with the first principal component scores. Among the three traits measured during the yield measurements, number of seeds and total seed weight had significant negative correlations only under the irrigation treatment conditions, whereas ten-seed weight had no significant correlation under either treatment condition. The eight aboveground traits were not significantly correlated with the second principal component scores. Pearson’s correlation coefficients were also calculated among the BLUEs of the eight aboveground traits (Figure S1). Under the irrigation treatment conditions, the correlations of fresh shoot weight with the number of seeds and total seed weight were 0.42 and 0.37, respectively, whereas under the drought treatment conditions they were lower, at 0.20 and 0.26, respectively.

**Figure 2.**
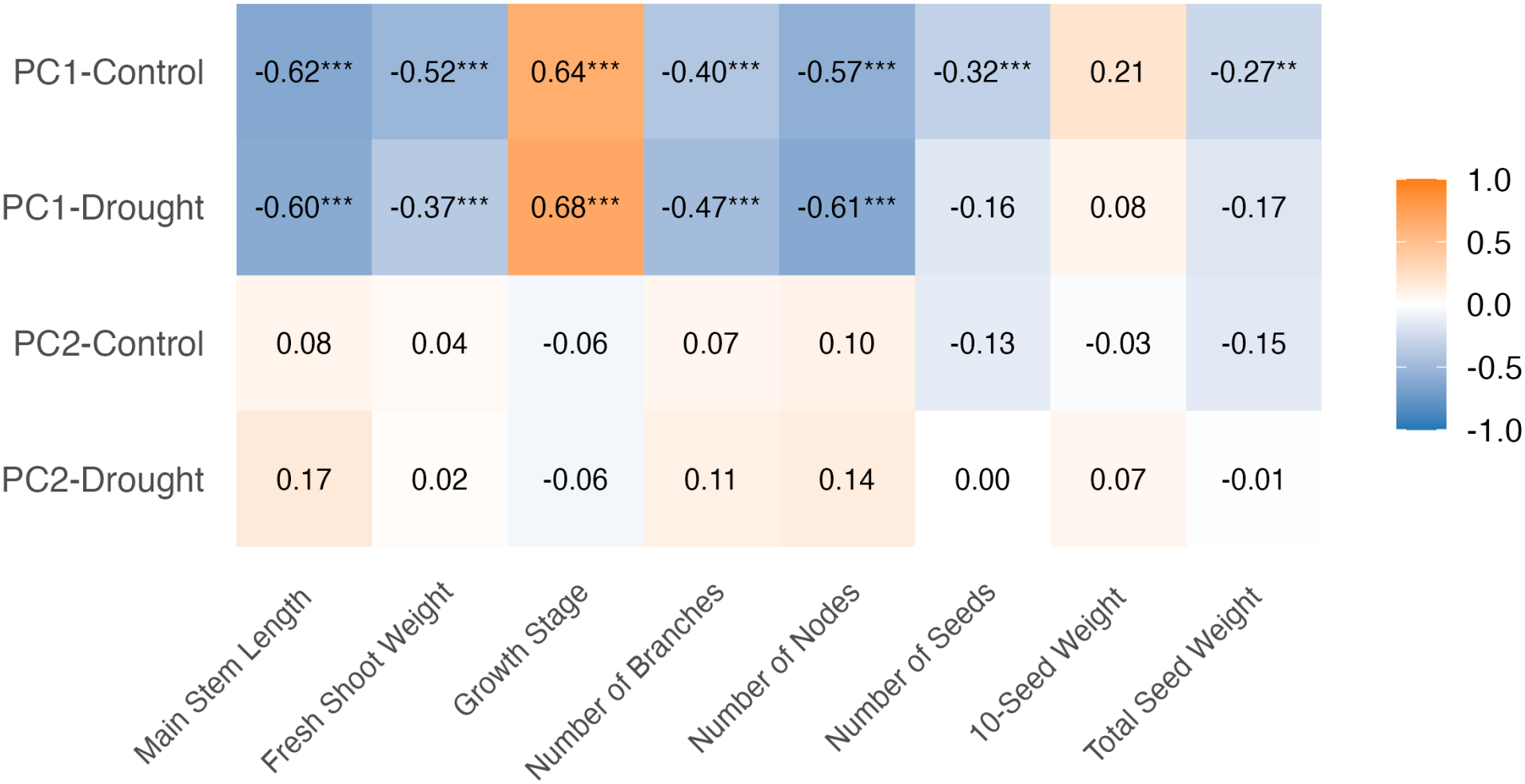
Correlations between principal component scores of leaf ionomic data and BLUEs of eight aboveground traits. Principal component scores were obtained from PCA, with correlations calculated for each water treatment. *, **, and *** indicate statistical significance at *p <* 0.05, 0.01, and 0.001, respectively, after the correction for multiple comparisons using the Holm method across all combinations of principal components, water treatments, and aboveground traits.

### 3.2 Correlations between the ionome and aboveground phenotypes

Pearson’s correlation coefficients between 19 ionomic values and eight aboveground traits were calculated for each year and water treatment combination in 2019 and 2020, with *p* values adjusted for multiple testing using the Holm method for each aboveground trait (Figure 3). In terms of correlations between ionomic values and fresh shoot weight within each year and treatment combination, Ca had a significant negative correlation in three of the four environments. Sr had a significant negative correlation only under drought treatment conditions. Growth stage was significantly positively correlated with Ca in all four environments. Additionally, it was significantly negatively correlated with K and Rb and positively correlated with Sr in all environments, except under irrigation treatment conditions in 2020. Moreover, it was positively correlated with Mn in all environments, with the exception of drought treatment conditions in 2020. P was significantly negatively correlated with growth stage only under drought treatment conditions in both years. Br was significantly correlated with growth stage in both environments in 2019. Total seed weight was significantly negatively correlated with Ca in both environments in 2020; no other element was significantly correlated with total seed weight in more than one environment. Correlations between 19 ionomic values and eight aboveground traits are summarized in Figure S2.

**Figure 3.**
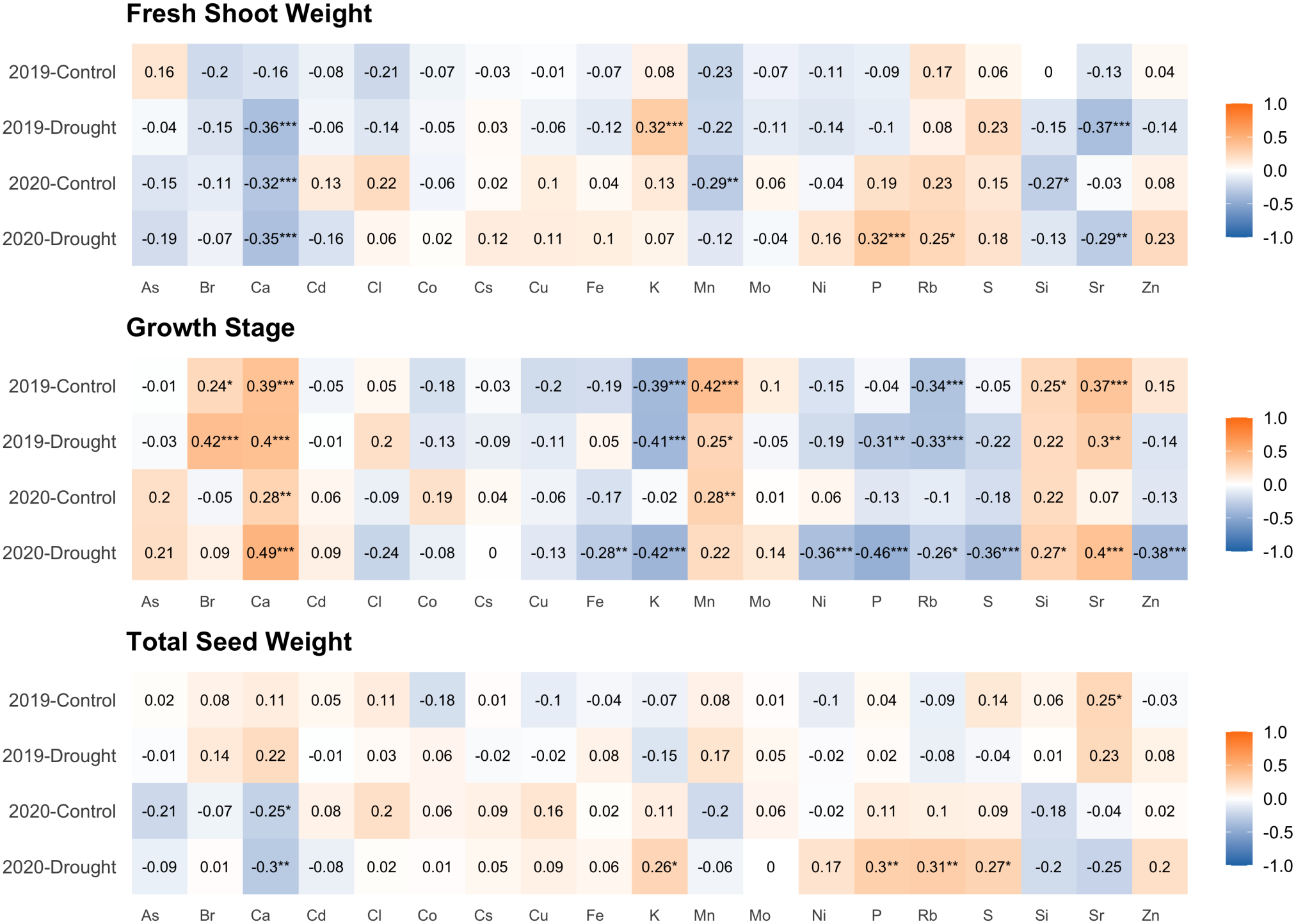
Correlations between 19 ionomic values in leaves and three aboveground traits in RILs. Correlations were calculated for each year and water treatment combination. *, **, and *** indicate statistical significance at *p <* 0.05, 0.01, and 0.001, respectively, after the correction for multiple comparisons using the Holm method for each aboveground trait.

### 3.3 Prediction accuracy within each year and treatment combination

The prediction accuracy of the five models for the eight aboveground traits was evaluated for each year and water treatment combination (Table 3; Figure 4). Prediction accuracy was highest for models that included an ionomic kernel (Models 1-2 to 1-5) in 30 of the 32 trait and environment combinations. At least one of the two models combining genomic and ionomic kernels (Models 1-2 and 1-3) was more accurate than the model using only the genomic kernel (Model 1-1) for four traits in each environment in 2019, two traits under irrigation treatment conditions in 2020, and six traits under drought treatment conditions in 2020. For fresh shoot weight under drought treatment conditions in 2019, the accuracy of Model 1-1 was 0.014, whereas that of Model 1-2 was 0.40. Models combining genomic and ionomic kernels (Models 1-4 and 1-5) were more accurate than Model 1-1 in all combinations, with the exception of number of seeds under drought treatment conditions in 2019, and ten-seed weight under irrigation treatment conditions in 2020. Excluding the combinations in which Model 1-1 had negative prediction accuracy, Models 1-4 and 1-5 were more accurate than Model 1-1 by 95% and 91% on average, respectively. Between the two ionomic kernels, the linear kernel (Model 1-2) was 28% more accurate on average than the Gaussian kernel (Model 1-3), excluding the combinations in which Model 1-3 had negative prediction accuracy.

**Figure 4.**
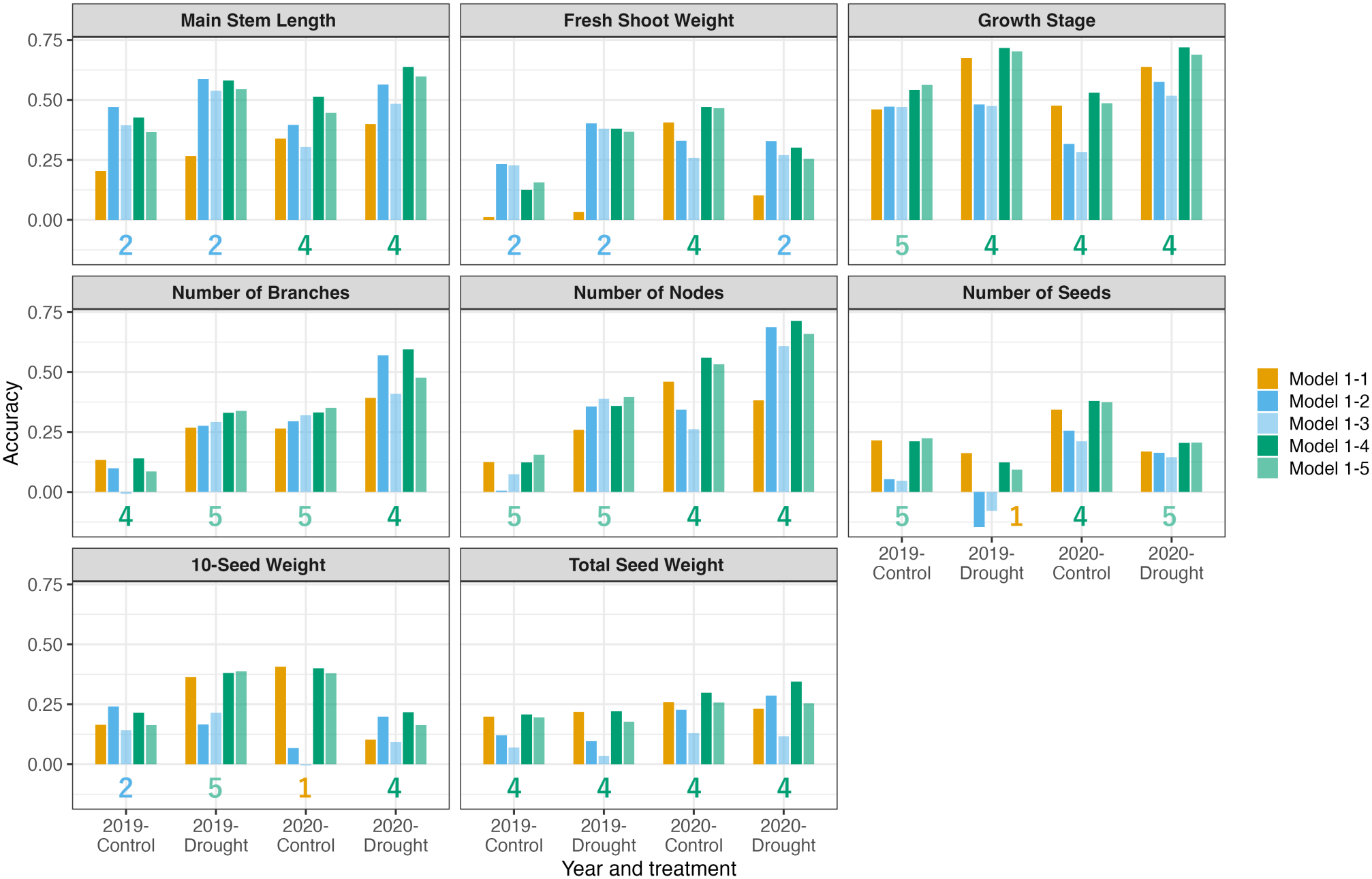
Prediction accuracy of five models for eight aboveground traits within each year and water treatment combination. Kernels and equations of Models 1-1 to 1-5 are summarized in Table 3. Model 1-1 uses only the genomic kernel, Models 1-2 and 1-3 use only linear and Gaussian ionomic kernels, respectively, and Models 1-4 and 1-5 combine the genomic kernel with linear and Gaussian ionomic kernels, respectively. The number below each panel indicates the model with the most accurate predictions among the five models.

### 3.4 Prediction accuracy across years and water treatments

The accuracy of the three models trained on three environments for predicting the remaining environment was evaluated for the eight aboveground traits (Table 4; Figure 5). The model that combined genomic and ionomic kernels without environmental fixed effects (Model 2-2) was more accurate than the model with environmental fixed effects and the genomic kernel (Model 2-1) in 12 of the 32 trait and environment combinations. The largest improvement was 180% for total seed weight under irrigation treatment condition in 2019. Adding the ionomic kernel to Model 2-1 (Model 2-3) improved prediction accuracy in 19 of the 32 combinations, including growth stage in all four environments. The largest improvement was 48%, which was observed for both fresh shoot weight and main stem length under drought treatment conditions in 2019. For fresh shoot weight, compared with Model 2-1, Model 2-3 was on average 20% less accurate under irrigation treatment conditions, but 33% more accurate under drought treatment conditions.

**Figure 5.**
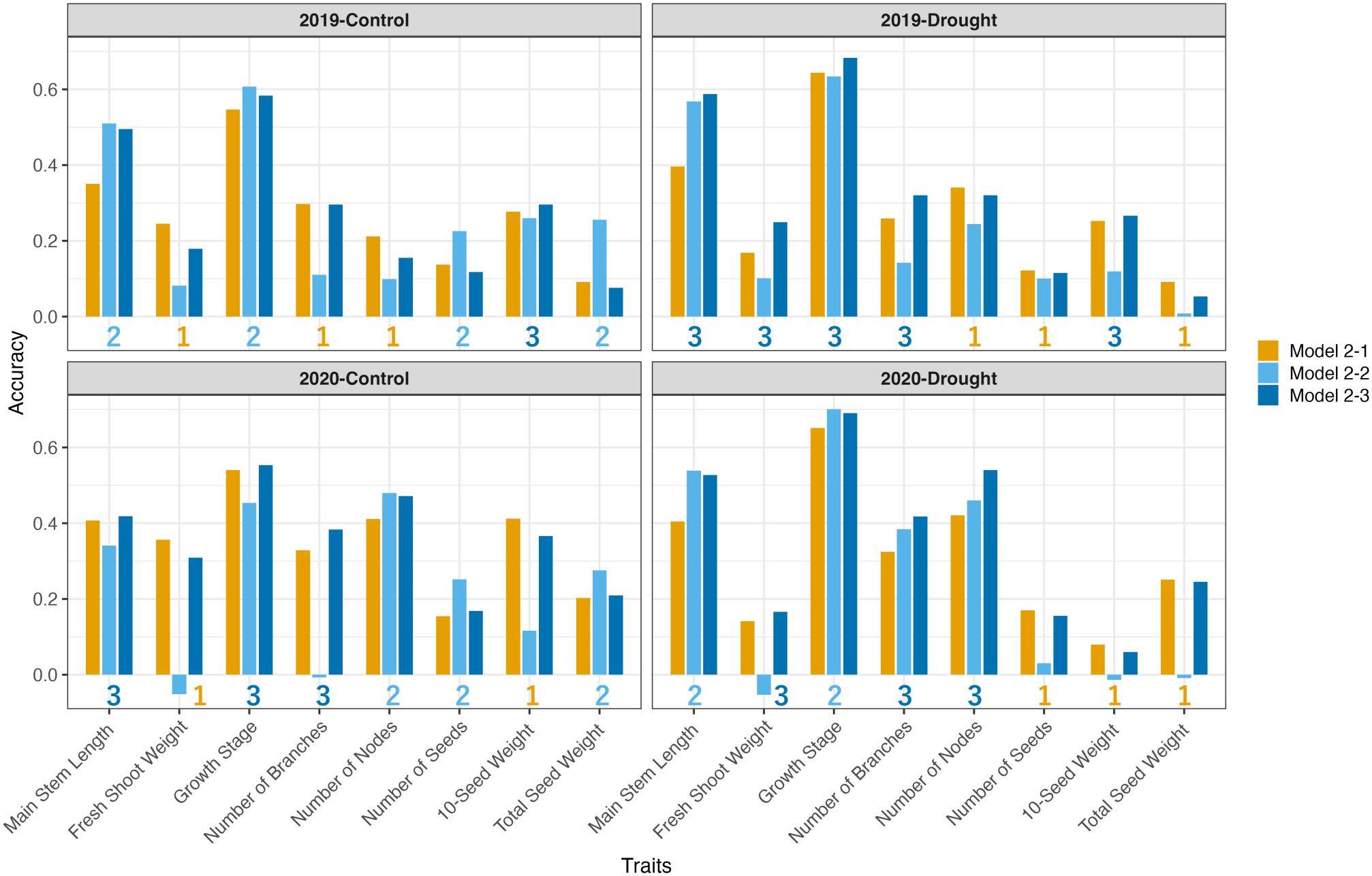
Prediction accuracy of three models for the eight aboveground traits in each environment predicted from the other three environments. Kernels and equations of Models 2-1 to 2-3 are summarized in Table 4. Model 2-1 uses environmental fixed effects and the genomic kernel, Model 2-2 combines genomic and ionomic kernels without environmental fixed effects, and Model 2-3 is Model 2-1 with an added ionomic kernel. The number below each panel indicates the model with the most accurate predictions among the three models.

### 3.5 Prediction accuracy for the progeny population

The accuracy of the predicted genotypic values in the progeny population was evaluated for the eight aboveground traits using six models trained on RILs for each water treatment (Table 5; Figure 6). Number of branches under drought treatment conditions was excluded from comparisons because of the negative prediction accuracy for this trait for all six models. The model that included the ionomic residual similarity kernel (Model 3-2) was the most accurate of the six models in eight of the 15 trait and treatment combinations: number of nodes, number of seeds, ten-seed weight, and total seed weight under irrigation treatment conditions as well as main stem length, fresh shoot weight, growth stage, and number of nodes under drought treatment conditions. For fresh shoot weight and number of nodes under drought treatment conditions, Model 3-2 was 6% and 25% more accurate, respectively, than the model using only the genomic kernel (Model 3-1). Among the models that included a spatial distance kernel (Models 3-3 to 3-6), the most accurate model differed among traits.

**Figure 6.**
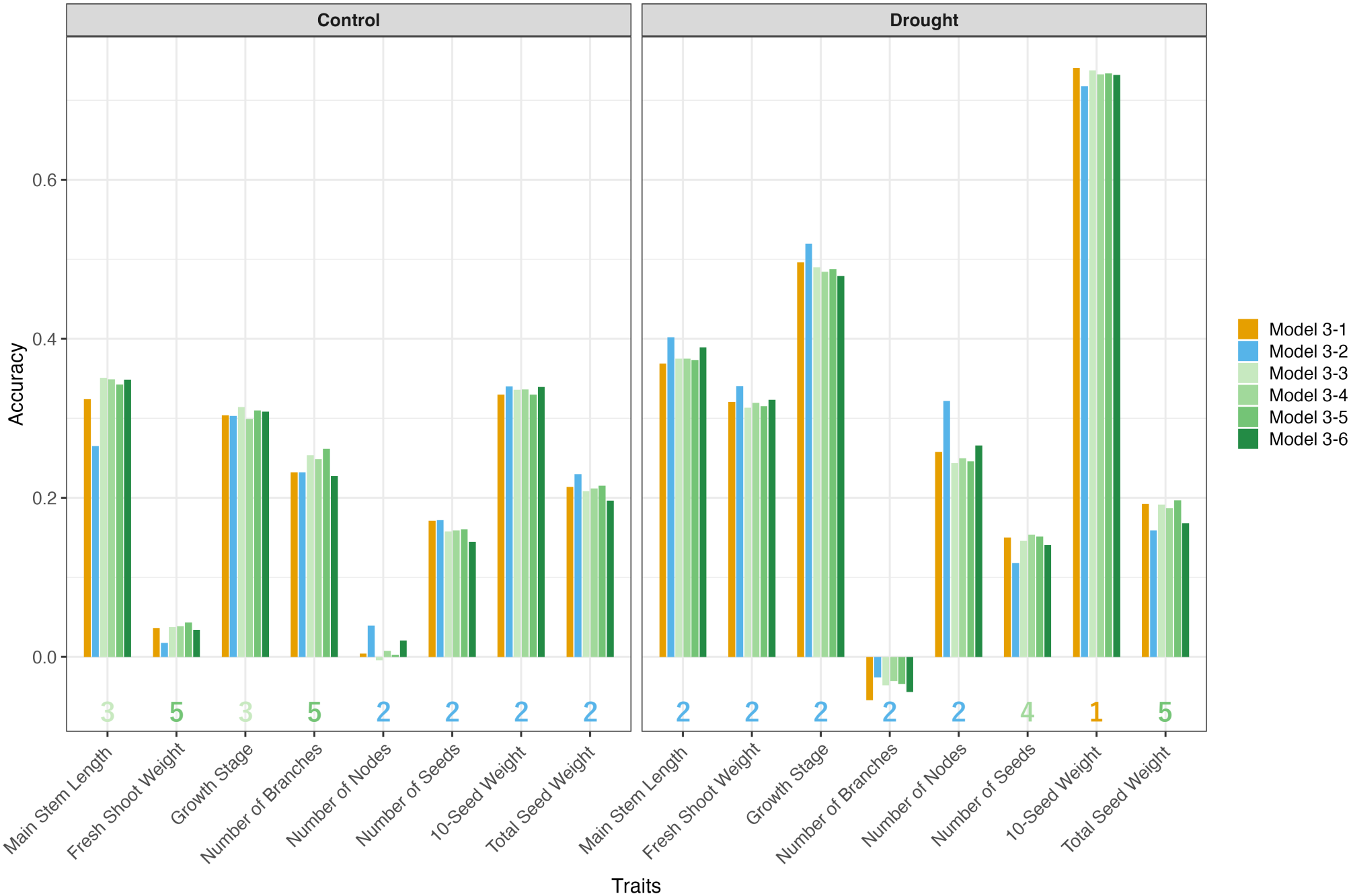
Prediction accuracy of six models for genotypic values of eight aboveground traits in the progeny population. Models were trained on RILs for each water treatment. Kernels and equations of Models 3-1 to 3-6 are summarized in Table 5. All six models include year as a fixed effect. Model 3-1 uses only the genomic kernel, Model 3-2 also includes the ionomic residual similarity kernel, and Models 3-3 to 3-6 also include one of the spatial distance kernels. The number below each panel indicates the model with the most accurate predictions among the six models.

The random effects of the ionomic residual similarity kernel estimated by Model 3-2 and those of the spatial distance kernel estimated by Model 3-4 were mapped onto plot coordinates. For fresh shoot weight in 2019, the random effects of the spatial distance kernel showed a gradient along the x axis of the field, whereas those of the ionomic residual similarity kernel had no clear spatial pattern (Figure 7). Similar patterns were observed for the other traits and years (Figure S3). These results suggest that the ionomic residual similarity kernel captured effects that the spatial distance kernel did not.

**Figure 7.**
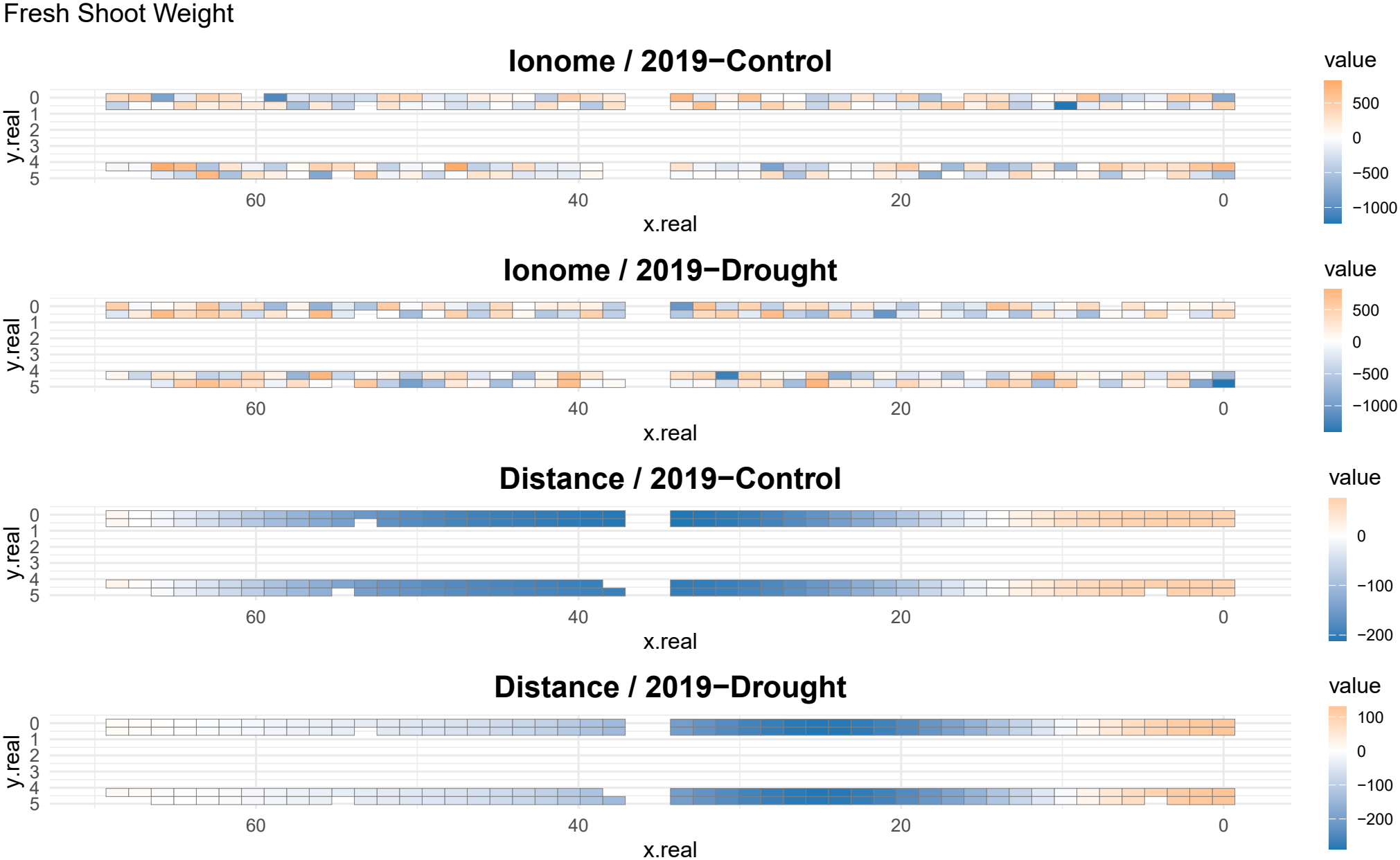
Spatial distributions of the random effects of the ionomic residual similarity kernel (Model 3-2) and the spatial distance kernel (Model 3-4) for fresh shoot weight in 2019. Each rectangle represents a microplot positioned according to its location in the field.

## 4 DISCUSSION

### 4.1 Relationships between the ionome and shoot phenotypes

The first principal component of the leaf ionome was characterized by negative loadings of K, S, and P and a positive loading of Ca (Figure 1b). These elements play important roles in soybean growth (Maathuis, 2009; Bagale, 2021). K, S, and P are readily remobilized from leaves during senescence, whereas Ca has low mobility in phloem (Maillard et al., 2015). Therefore, a high score on the first principal component indicates leaves at a more advanced developmental stage, consistent with its positive correlation with growth stage and negative correlations with main stem length, fresh shoot weight, number of branches, and number of nodes under both water treatment conditions (Figure 2). The first principal component was correlated with number of seeds and total seed weight only under irrigation treatment conditions. In soybean, drought stress weakens the relationships between sources and sinks among leaves, pod walls, and seeds (Du et al., 2024), which may weaken the link between the nutritional status reflected in the leaf ionome and seed formation. The relatively weak correlations between fresh shoot weight and yield traits under drought treatment conditions (Figure S1) support this interpretation.

Many elements had high loadings on the second principal component only under irrigation treatment conditions (Figure 1b). Water stress alters leaf ionomic values in soybean (Eisvand and Smith, 2025). In addition, genotype by water treatment interactions have been reported for the leaf ionomic values of K, P, Ca, Cu, Fe, Na, and B (Bellaloui et al., 2013). K, P, Cu, and Fe, which had high loadings on the second principal component only under irrigation treatment conditions, overlapped with these elements, suggesting that the second principal component reflects genotype by environment interactions in the leaf ionome.

### 4.2 Usefulness of the ionome for prediction

Ionomic data were useful for predicting aboveground traits within each year and water treatment combination (Figure 4). For fresh shoot weight under drought treatment conditions in 2019, the prediction accuracy was 0.014 for the model using only genomic data, but 0.40 for the model using only ionomic data. In the same environment, Ca, K, and Sr were significantly correlated with fresh shoot weight (Figure 3), which may have contributed to this accuracy. In a previous study involving hydroponically grown maize, predictions based on ionomic data were at least as accurate as those based on genomic data (Stich et al., 2020). This earlier finding along with the results of the present study indicates that the ionome contains useful information for predicting phenotypic values within an environment. Prediction accuracy was greater when ionomic and genomic data were combined than when genomic data were considered alone in 30 of the 32 trait and environment combinations. The ionome may reflect differences in the microenvironments of individual plants and the resulting physiological status, even within the same environment (Salt et al., 2008). Thus, ionomic data may complement genomic data, which mainly capture genetic differences, with information on the physiological responses to environmental conditions.

For predictions across years and water treatments, the model combining genomic and ionomic kernels without environmental fixed effects (Model 2-2) was more accurate than the model with environmental fixed effects and the genomic kernel (Model 2-1) for several traits (Figure 5). Soybean leaf ionomic values vary with water availability (Bellaloui et al., 2013). In this study, loadings on the second principal component differed between the water treatments (Figure 1b). Accordingly, the ionomic kernel may capture environmental differences between years and water treatments and partly substitute for environmental fixed effects. Adding the ionomic kernel to Model 2-1 (Model 2-3) also increased the accuracy of predictions for several traits, especially fresh shoot weight when drought treatment was the target environmental condition. This suggests that ionomic data capture genotype by environment interactions and variations in the physiological status within environments.

Model 2-3 consistently improved prediction accuracy only for growth stage; consistent improvements across all environments were not detected for the other traits. This inconsistency may have been because the relationships between aboveground traits and leaf ionomic values vary among environments. Ca was positively correlated with growth stage in all four environments (Figure 3), consistent with the low harvest index of Ca in soybean (Bender et al., 2015) and its low mobility in phloem (Gilliham et al., 2011). Therefore, the leaf Ca value may serve as an indicator of growth stage regardless of the environment. By contrast, Br, Fe, K, Mn, Ni, P, Rb, S, Si, Sr, and Zn were significantly correlated with aboveground traits only in specific environments, which may have contributed to the inconsistent improvements in prediction accuracy.

### 4.3 Ionomic data from the training population for efficient progeny selection

Adding the ionomic residual similarity kernel to the genomic kernel improved the accuracy of the predicted genotypic values in the progeny population for several traits (Figure 6). Under drought treatment conditions, this improvement was observed for main stem length, fresh shoot weight, growth stage, and number of nodes. For these traits, models using only ionomic data were on average more accurate within each environment under drought treatment conditions than under irrigation treatment conditions (Figure 4). The physiological status of plants may be more strongly reflected in the ionome under drought stress, allowing the ionomic residual similarity kernel to correct for nongenetic effects relatively effectively. For these four traits under drought treatment conditions, the model with the ionomic residual similarity kernel was also more accurate than the models with spatial distance kernels (Figure 6). Spatial heterogeneity within fields affects the evaluation of genotypes in field trials; block effects alone may not adequately account for it. Spatial distance kernels based on physical distances between plots have been proposed to address this problem; they were useful in simulation and in sorghum and cassava (Elias et al., 2018; Ishimori et al., 2021). In this study, the random effects of the spatial distance kernel showed a gradient across the field, whereas those of the ionomic residual similarity kernel showed no clear spatial pattern (Figure 7). Therefore, the ionomic residual similarity kernel may capture local variations that physical distance alone cannot represent, making ionomic information more useful than spatial distance information for correcting nongenetic effects.

For genomic prediction, traits measured using unmanned aerial vehicles and other phenotyping platforms have been widely considered as secondary traits for improving the prediction of genotypic values for target traits (Rutkoski et al., 2016). These models improve prediction accuracy mainly when secondary traits are also measured in the test population, and they offer little advantage over single trait genomic prediction when secondary traits are unavailable (Bhatta et al., 2020; Gill et al., 2021; Gaire et al., 2022). However, secondary traits often cannot be measured in the test population when promising individuals are selected using DNA extracted from seeds before sowing or from seedlings before transplanting, or when generations are rapidly advanced under greenhouse conditions. In the present study, ionomic data were collected only from the training population. Additionally, genotypic values of the progeny population, which was not evaluated in the same year as RILs, were predicted on the basis of genomic data alone. The improvement in prediction accuracy under this scenario suggests that ionomic data from the training population can account for nongenetic effects on phenotypes, thereby improving the estimation of genotypic values. Considering that this approach does not require measurements for the individuals to be predicted, it may enable relatively accurate and efficient selection of progeny on the basis of genomic data.

## CONFLICT OF INTEREST STATEMENT

The authors declare that the research was conducted in the absence of any commercial or financial relationships that could be construed as a potential conflict of interest.

## AUTHOR CONTRIBUTIONS

HTa: Formal analysis, Methodology, Software, Visualization, Writing – original draft; YO: Conceptualization, Data curation, Funding acquisition, Investigation, Resources; YT: Conceptualization, Data curation, Investigation; MT: Funding acquisition, Investigation; AK: Funding acquisition, Investigation, Resources; HTs: Funding acquisition, Investigation; HI: Conceptualization, Funding acquisition, Investigation, Project administration, Supervision, Writing – review & editing; KS: Conceptualization, Data curation, Investigation, Methodology, Supervision, Writing – original draft, Writing – review & editing.

## FUNDING

This study was supported by JST CREST, Japan (grant number JPMJCR16O2), JSPS KAKENHI (grant number JP23K23572), and JST ALCA-Next, Japan (grant number JPMJAN23D1). The funders had no role in the study design, data collection and analysis, decision to publish, or preparation of the manuscript.

## ACKNOWLEDGMENTS

We thank Yuji Yamasaki, Hirokazu Takahashi, Hideki Takanashi, Yushiro Fuji, Mikio Nakazono, and Toru Fujiwara for their assistance with data collection. We are also grateful to the technical staff at the Arid Land Research Center, Tottori University, and to Izumi Higashida for their support. The authors used Claude Fable 5.2 (Anthropic) to check consistency and improve the English wording, and take full responsibility for the content.

## SUPPLEMENTAL DATA

### DATA AVAILABILITY STATEMENT

The datasets generated and analyzed for this study can be found in the R_ionome-paper-analysis repository.

## Notes

### Competing Interest Statement

The authors have declared no competing interest.

