## Supplemental File for "Leaf ionomic data improve genomic prediction for soybean lines and their progeny under contrasting water conditions"

### *Supplementary Material*

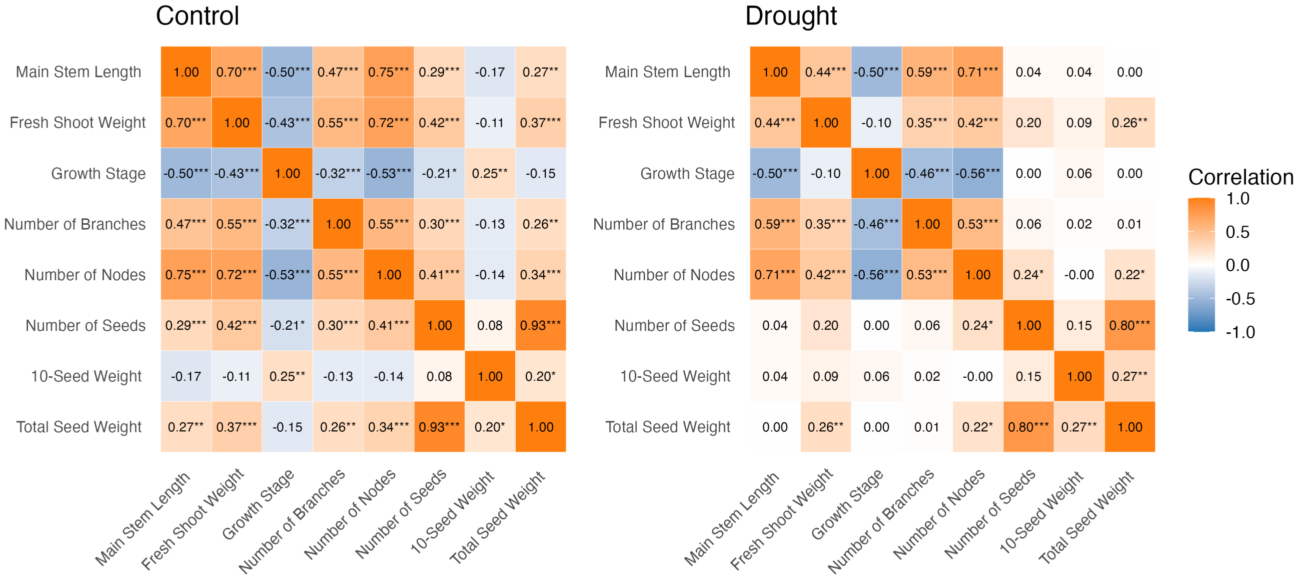


**Figure S1. Correlation coefficients among BLUEs of eight aboveground traits.** *, **, and *** indicate statistical significance at $p < 0.05$, $0.01$, and $0.001$, respectively, after the correction for multiple comparisons using the Holm method for each water treatment.

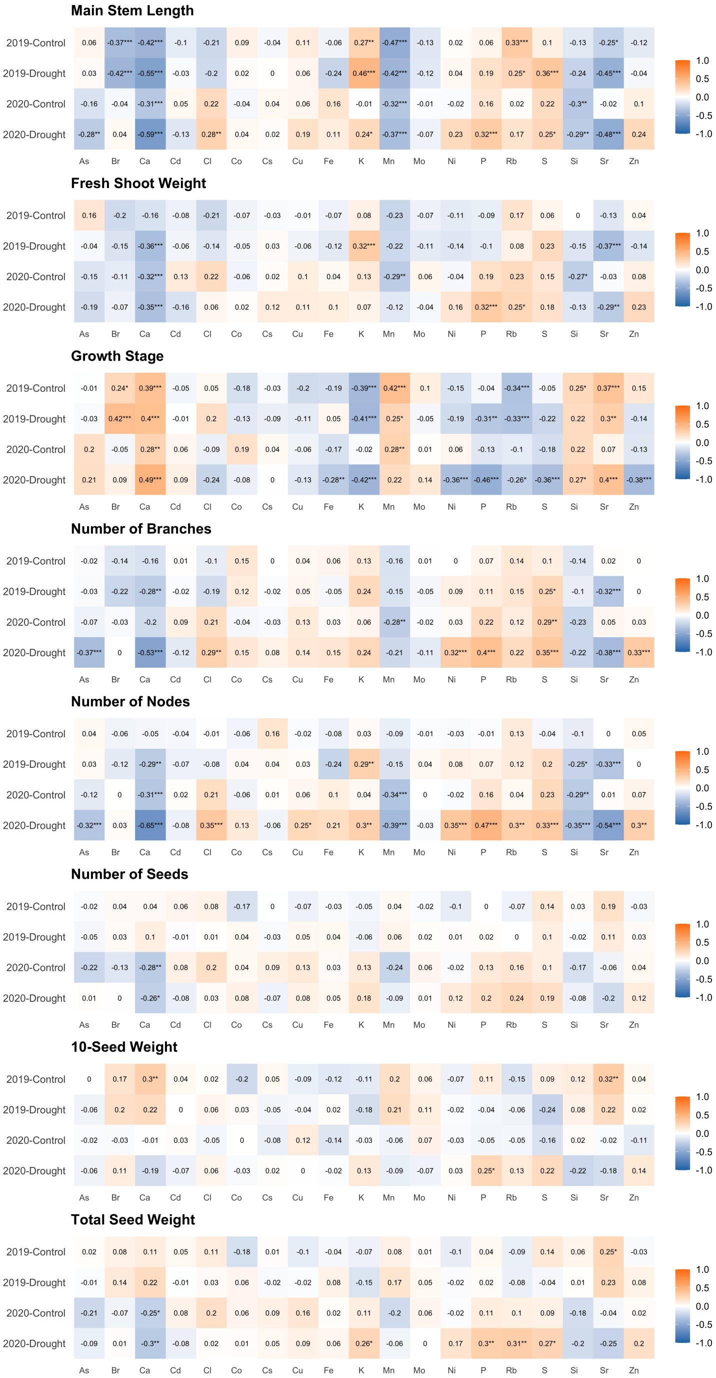


**Figure S2. Correlations between 19 ionomic values in leaves and eight aboveground traits in RILs.** Correlations were calculated for each year and water treatment combination. *, **, and *** indicate statistical significance at $p < 0.05$, $0.01$, and $0.001$, respectively, after the correction for multiple comparisons using the Holm method for each aboveground trait.

Main Stem Length

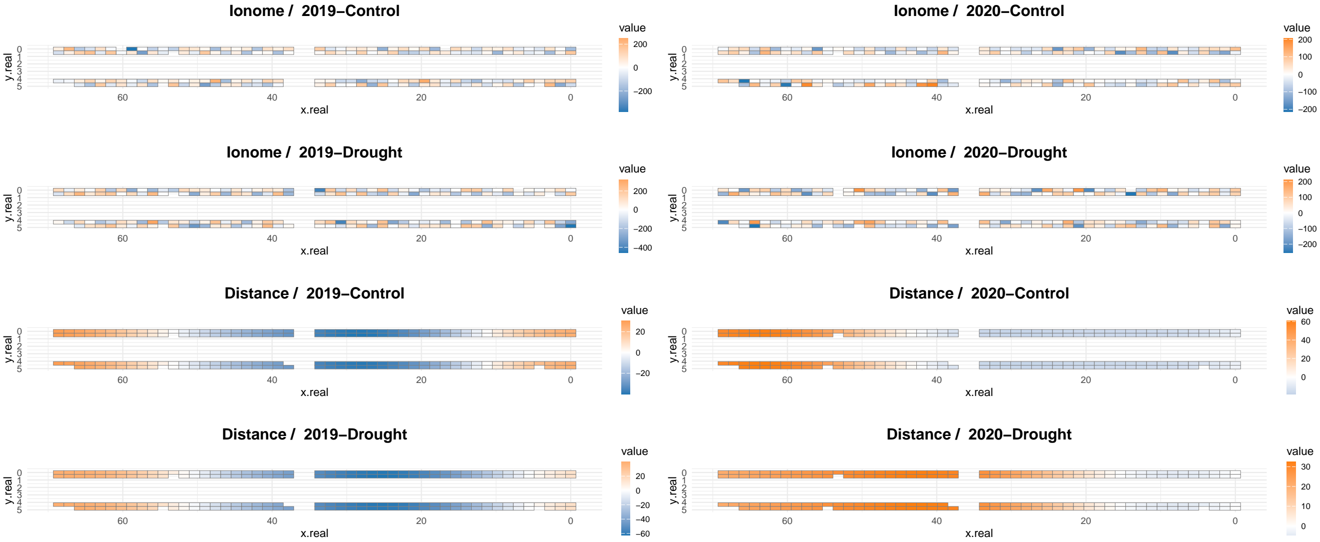


Fresh Shoot Weight

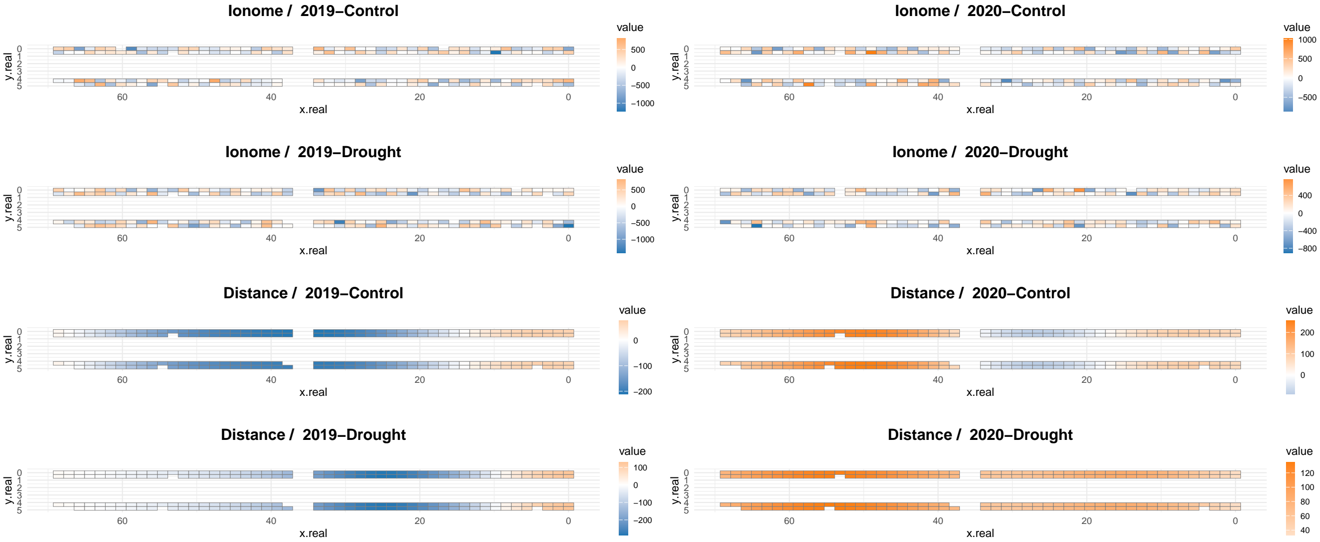

Growth Stage

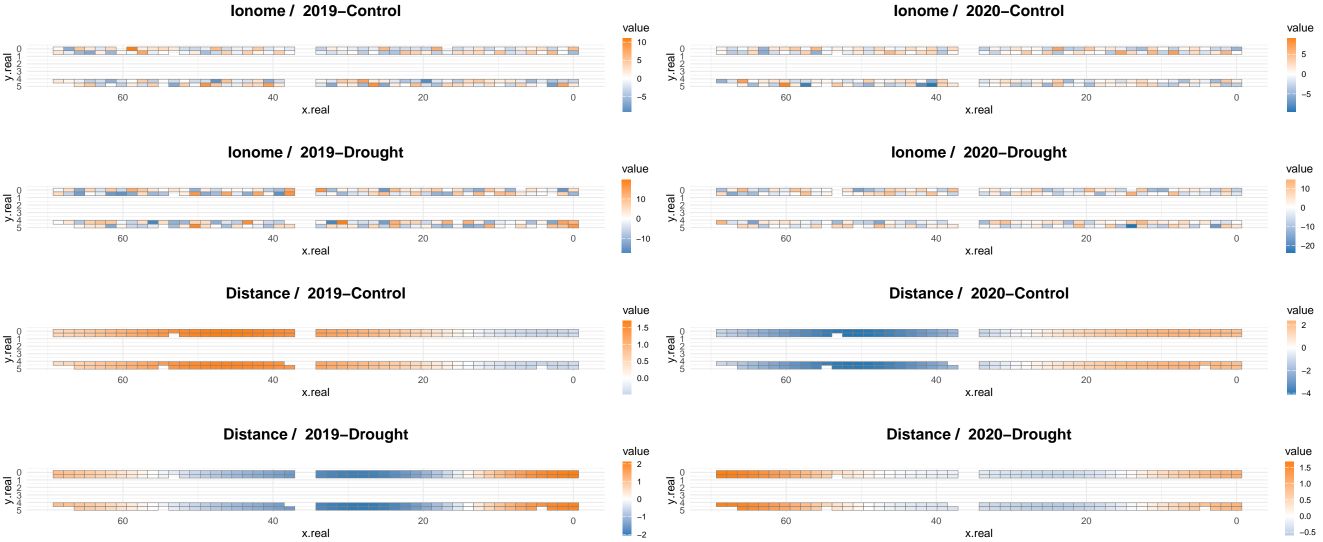


Number of Branches

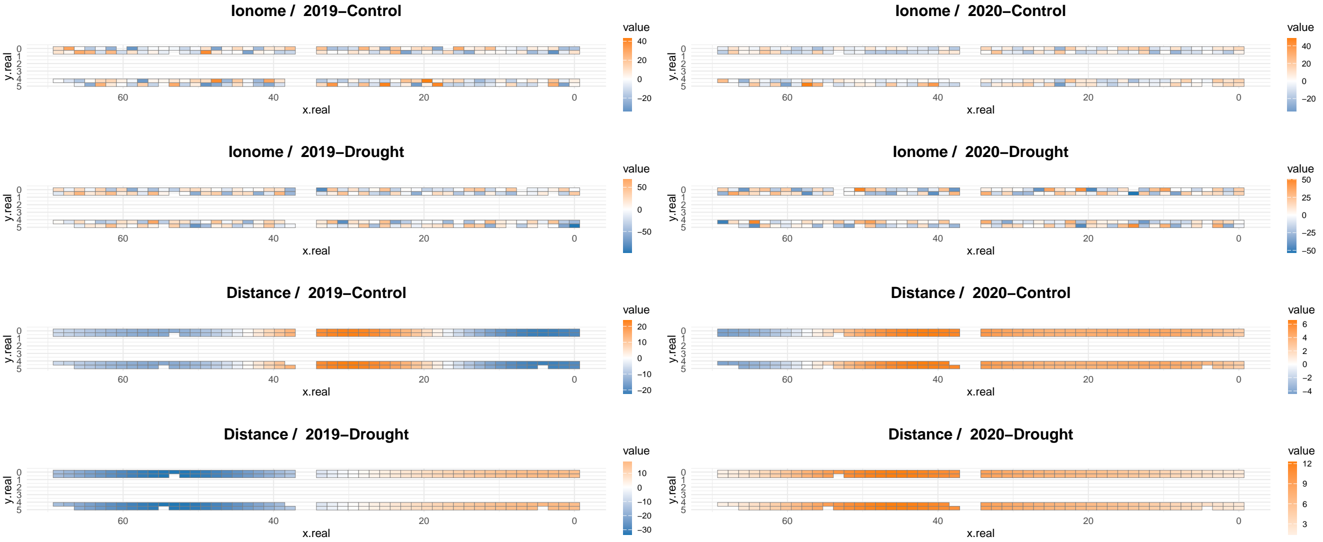

Number of Nodes

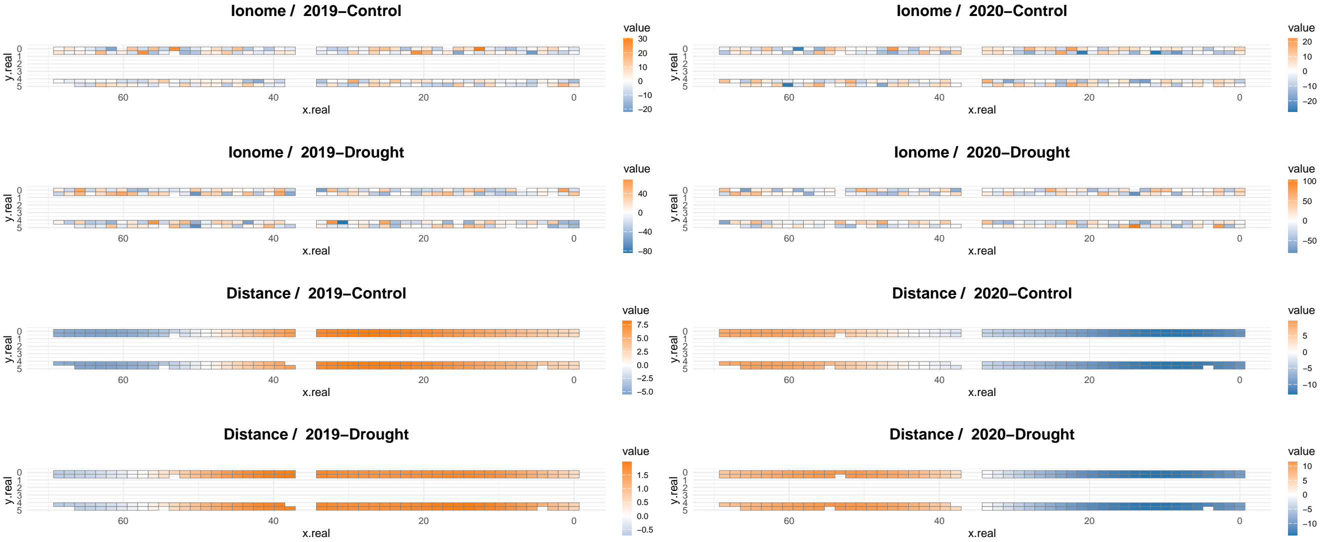


Number of Seeds

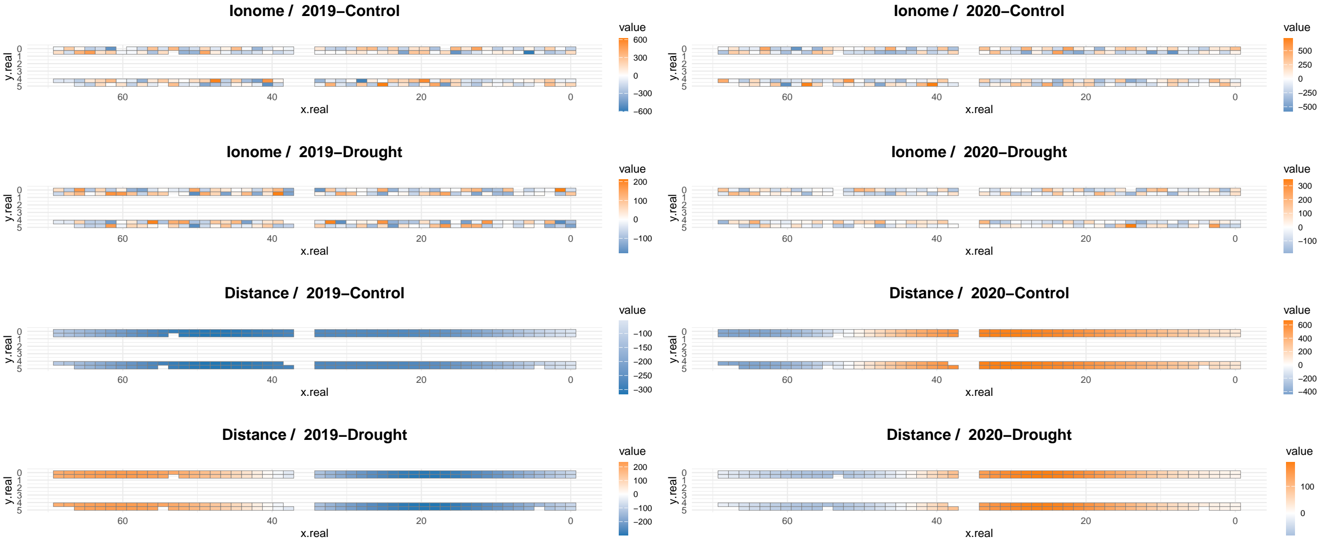

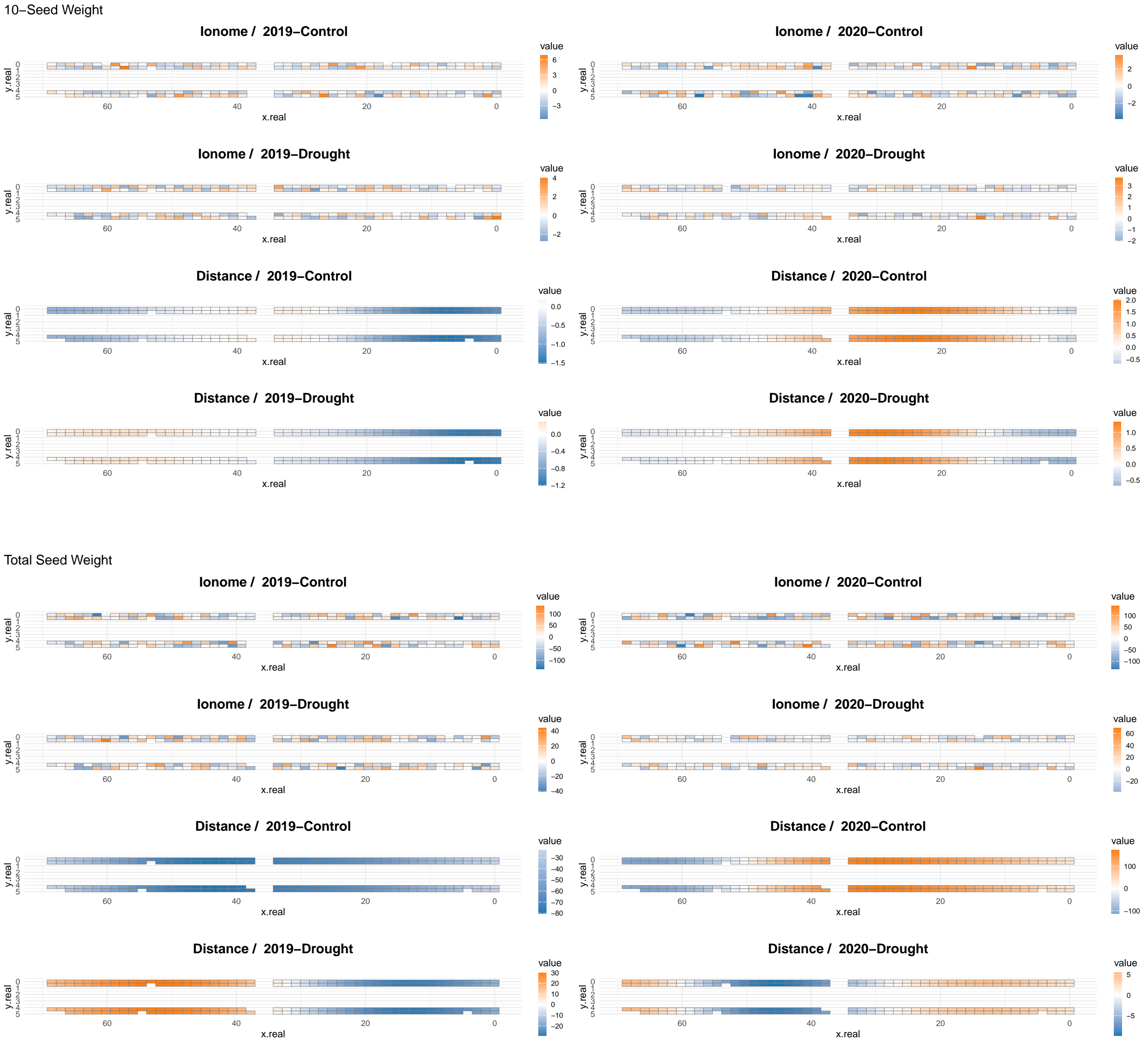


**Figure S3. Spatial distributions of the random effects of the ionomic residual similarity kernel (Model 3-2) and the spatial distance kernel (Model 3-4) for each aboveground trait.** Each rectangle represents a microplot positioned according to its location in the field. Results are shown for main stem length and fresh shoot weight, growth stage and number of branches, number of nodes and number of seeds, and ten-seed weight and total seed weight.

**Table S1.** RIL crosses used to develop the progeny population. Each value shows the number of progeny individuals allocated to each cross under the control and drought treatments, and the value in parentheses shows the number of microplots.

| Parent 1 | Parent 2 | Control | Drought |
|---|---|---|---|
| E71N007 | E71N008 | 32 (8) | 32 (8) |
| E71N007 | E71N091 | 32 (8) | 32 (8) |
| E71N008 | E71N054 | 32 (8) | 32 (8) |
| E71N014 | E71N157 | 32 (8) | 31 (8) |
| E71N018 | E71N007 | 31 (8) | 31 (8) |
| E71N054 | E71N152 | 31 (8) | 31 (8) |
| E71N091 | E71N014 | 32 (8) | 31 (8) |
| E71N152 | E71N007 | 32 (8) | 31 (8) |
| E71N152 | E71N018 | 32 (8) | 31 (8) |
| E71N152 | E71N157 | 32 (8) | 31 (8) |
| E71N157 | E71N007 | 32 (8) | 31 (8) |
| E71N157 | E71N008 | 32 (8) | 32 (8) |
| E71N157 | E71N018 | 63 (16) | 64 (16) |
| E71N157 | E71N054 | 31 (8) | 31 (8) |

**Table S2.** Number of individuals used for genotypic value prediction in the progeny population.

| Treatment | Trait | n |
|---|---|---|
| Control | Main Stem Length | 214 |
| Control | Fresh Shoot Weight | 213 |
| Control | Growth Stage | 213 |
| Control | Number of Branches | 214 |
| Control | Number of Nodes | 214 |
| Control | Number of Seeds | 202 |
| Control | Ten-Seed Weight | 201 |
| Control | Total Seed Weight | 202 |
| Drought | Main Stem Length | 217 |
| Drought | Fresh Shoot Weight | 216 |
| Drought | Growth Stage | 217 |
| Drought | Number of Branches | 217 |
| Drought | Number of Nodes | 217 |
| Drought | Number of Seeds | 214 |
| Drought | Ten-Seed Weight | 214 |
| Drought | Total Seed Weight | 214 |
